# A reserve pool of compacted mitochondrial DNA is protected against the accumulation of mutations

**DOI:** 10.64898/2026.12.04.771279

**Authors:** Rebecca F Fang, Linhan Wang, Natalie Gill, Adriann J Brodeth, Vijay Ramani, Seth L Shipman

## Abstract

Mitochondrial DNA (mtDNA) architecture differs from nuclear DNA. Rather than displaying regional differences in accessibility, mtDNA accessibility has been shown to vary primarily at a per-molecule level with molecules falling into two populations: one largely accessible and another largely inaccessible due to compaction by TFAM. It has been hypothesized that this compaction could protect molecules from DNA damage, creating a genetic reservoir. Yet, the relationship between mtDNA architecture and mtDNA mutational burden remains untested. Here, we use mitochondrial SAMOSA (mtSAMOSA), an amplification-free, long-read sequencing-based approach that combines EcoGII adenine methyltransferase footprinting with strand-resolved sequencing to jointly measure accessibility, single-stranded mismatches, and double-stranded variants on individual full-length mtDNA molecules. We confirmed that, in HEK293T cells, mtDNA segregated into a predominant, largely inaccessible population and a rare, highly accessible population with regional footprints at the D-loop and TFAM- and MTERF-associated sites. Using a DddA-derived mitochondrial cytosine base editor system, we showed that strand-separated PacBio sequencing can distinguish uracil-containing mismatches from double-stranded C-to-T edits, validating the approach for quantification of single-stranded mismatches. Examining natural variants, we found that highly accessible mtDNA molecules carry increased burdens of both single-stranded and double-stranded variants. Together, mtSAMOSA couples mtDNA accessibility and mutation state at a per-molecule level and correlates open accessibility states with increased mtDNA mismatch and variant burden.

## INTRODUCTION

Human mitochondria, descended from an endosymbiotic alphaproteobacterial ancestor, have retained a compact circular genome of ∼16.6 kb that encodes 13 proteins, 2 rRNAs, and 22 tRNAs^1,2^. Unlike the nuclear genome, mitochondrial DNA (mtDNA) molecules are maintained at hundreds to thousands of copies per cell and packaged into nucleoprotein complexes, called nucleoids, distributed across the mitochondrial network. Super resolution fluorescence and electron microscopy studies have shown that each nucleoid typically contains one to two mtDNA molecules and functions as an independent unit for mtDNA maintenance, replication, and transcription^3,4^.

Nucleoids contain proteins involved in mtDNA packaging, replication, transcription, and repair, including mitochondrial transcription factor A (TFAM), mitochondrial single-stranded DNA-binding protein (mtSSB), DNA polymerase γ (POLG), and the TWINKLE helicase^5,6,7^.

TFAM, a high-mobility group DNA-binding protein, is the primary structural and a transcriptional regulator of nucleoids. At mitochondrial promoters, TFAM binds to specific sequences at the heavy and light strand promoter regions to bend DNA and recruit transcription machinery^8,9^. Across the rest of the mitochondrial genome, TFAM binds mtDNA in a largely sequence-nonspecific manner to fold and compact mtDNA^10^. TFAM-mediated compaction can restrict mtDNA replication and transcription in vitro^11^. Recent single-molecule studies have demonstrated that mtDNA accessibility is organized differently from nuclear chromatin. Whereas the nuclear genome has regions of local accessibility and inaccessibility across individual chromatin fibers, mtDNA accessibility exhibits an all-or-none pattern, where molecules are either broadly accessible or inaccessible ^12, 13, 14^. Inaccessible mtDNA molecules are heavily bound and compacted by TFAM.

The biological consequences of this binary architecture are unclear. Somatic mitochondrial mutation rates exceed those of the nuclear DNA by approximately one order of magnitude, likely resulting from the high replication burden of the multicopy mitochondrial genome, oxidative stress in the mitochondrial compartment, and a reduced set of DNA repair proteins relative to the nucleus^16^. One hypothesis is that TFAM compaction creates a genetic reservoir of mtDNA molecules in which lower accessibility lowers exposure to environmental and replicative mutational stress^17^. However, conventional mtDNA sequencing methods cannot distinguish between double-stranded DNA variants and the single-stranded mutations that precede their formation nor can they link accessibility state of mutation profile per mtDNA molecule. Thus, whether the accessibility state of a mtDNA molecule affects its mutation profile remains unresolved. Addressing this question requires a single-molecule approach that preserves native DNA information while simultaneously measuring DNA accessibility.

Here, amplification-free, full-length mtDNA sequencing is combined with strand-resolved mismatch detection and exogenous adenine methyltransferase footprinting to couple measurements of mtDNA architecture and mutation profile at single-molecule resolution. Recent advances in single-molecule sequencing have enabled direction detection native single-stranded mismatches and DNA damage alongside double-stranded mutations^18^. The approach couples strand-resolved mismatch and variant detection with mapping accessibility across individual, full-length mtDNA molecules.

Applied to human mtDNA, this method reveals a pattern of single-stranded mismatches and double-stranded mutations that are both enriched in accessible mtDNA molecules. Inaccessible molecules carry a lower mutational burden, consistent with a model in which compacted molecules serve as a protected genetic reservoir. Together, these findings link nucleoid architecture to mitochondrial genome integrity.

## RESULTS

### Single-molecule mitochondrial SAMOSA (mtSAMOSA) reveals discrete mtDNA packaging states and regional footprints

To resolve mitochondrial DNA accessibility on individual, native genomes, we adapted SAMOSA to isolated wild-type human HEK293T derived mitochondria and coupled adenine methylation footprinting to long-read PacBio sequencing (Fig. 1A, B)^13^. This strategy is conceptually similar to the recently published mtFiber-seq, which uses Hia-5 adenine methylation and long-read sequencing to measure mtDNA accessibility^14^. Because EcoGII methyltransferase preferentially methylates exposed adenines, accessible mitochondrial DNA is expected to accumulate methylation, whereas compacted or protein-protected regions remain unmethylated. PacBio polymerase interpulse duration (IPD) provides a readout of methylation at a single-molecule level due to slowing of the polymerase at methylated positions (Fig. 1B). This strategy, therefore, converts native mtDNA accessibility into a quantifiable methylation signal.

**Figure 1.**
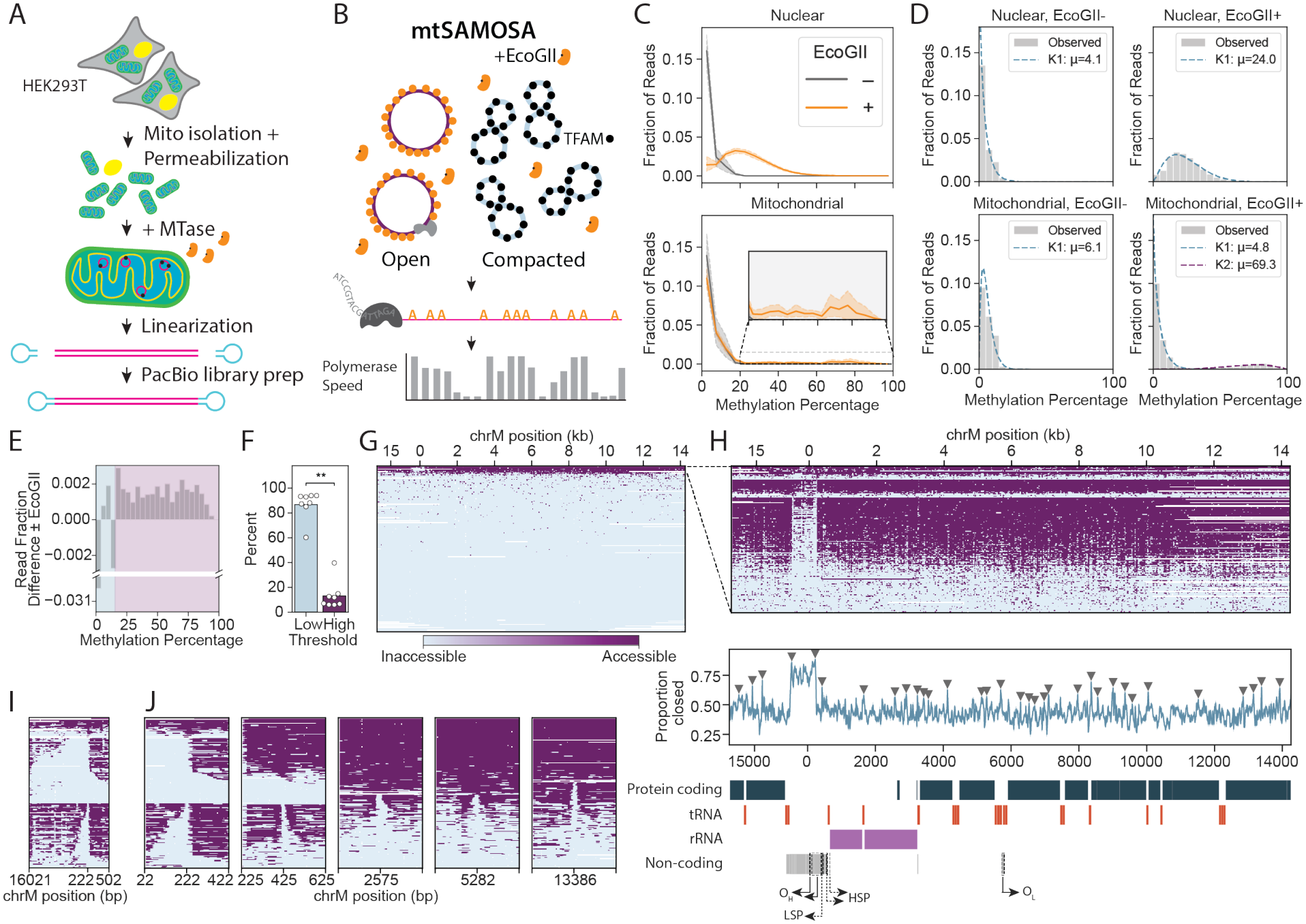
– Single-molecule mitochondrial SAMOSA (mtSAMOSA) reveals discrete mtDNA packaging states and regional footprints. **A)** Workflow for mtSAMOSA profiling. Mitochondria from wild-type HEK293T cells were isolated and permeabilized, treated with EcoGII methyltransferase, linearized, and prepared for long-read PacBio sequencing. **B)** Conceptual schematic of mtSAMOSA. EcoGII methylates exposed adenines on accessible mtDNA, whereas compacted or protein-bound regions are protected against methylation. PacBio sequencing polymerase kinetics, measured by interpulse duration, were used to predict adenine methylation and therefore, DNA accessibility along mtDNA molecules. **C)** Distribution of methylated adenine percentage per molecule for mitochondrial and nuclear reads with and without EcoGII treatment. Inset shows the high-methylation subpopulation of EcoGII-treated mtDNA reads. **D)** Beta mixture model fits for nuclear and mitochondrial per molecule adenine methylation distributions. No-EcoGII samples were used as the experimental null for the background or unmethylated signal. EcoGII-treated nuclear DNA was described by a single component centered at 24.0% methylated adenines, whereas EcoGII-treated mitochondrial DNA was described by 2 components: a low-methylation component centered at 4.8% and a high-methylation component centered at 69.3% methylated adenines that was absent from the no-EcoGII control. No-EcoGII nuclear and mitochondrial DNA were each described by a single component centered at 4.1 and 6.1%, respectively. **E)** Residual distribution generated by subtracting no-EcoGII mitochondrial methylation distribution from EcoGII-treated mitochondrial methylation distribution. A threshold of 15.5% adenine methylation was determined from the 99th percentile of the no-EcoGII background distribution and separates low-methylation molecules on the left from high-methylation molecules on the right. **F)** Percentage of EcoGII-treated mtDNA molecules classified as low- or high-methylation using the 15.5% methylated adenines threshold. Points represent individual, biological replicates. Bars show the mean percentage of molecules. n=8 paired biological replicates, P=7.81e-03 by Wilcoxon signed-rank test. **G)** Single-molecule accessibility heatmap after conversion of adenine methylation calls to base-level accessibility probabilities using a hidden Markov model (HMM) with transition probability 0.001. Rows represent individual mtDNA molecules with a length of at least 12kb. Columns represent mitochondrial genome position. Purple indicates accessible DNA, whereas light blue indicates inaccessible DNA. **H)** Accessibility heatmap of high-methylation mtDNA molecules. Sorting by accessibility at anchor positions, 16,100 and 222 bp, revealed regional protected domains within broadly accessible molecules. The line plot shows the mean per-position proportion of broadly accessible group molecules in a locally closed state, smoothed with a bin of 10 bp. Gray triangles indicate local maxima by median absolute deviation (MAD)-based peak calling; local accessibility-window plots centered on each peak are shown in Fig. S2B. Mitochondrial genome annotations are shown below. **I)** Local accessibility window heatmap of high-methylation mtDNA molecules across the D-loop, non-coding control region which spans the circular mtDNA genome junction, 16,021-502 bp. Sorting by accessibility and footprint size at anchor position, 222 bp, reveals two subgroups of D-loop protected molecules within broadly accessible molecules. **J)** Local accessibility windows showing short, protected footprints associated with previously reported TFAM binding sites, around positions 222 bp, 425 bp, 2,572 bp, 5,282 bp, and 3,386 bp ± 200 bp window.

N6-methyl-deoxyadenosine (6mA) prediction on adenines showed EcoGII-dependent methylation across both nuclear and mitochondrial A/T sites. Whereas nuclear DNA showed a continuously graded, unimodal distribution of per-molecule methylation, mitochondrial reads separated into two distinct methylation classes: a predominant low-methylation state and a minority high-methylation state (Fig. 1C). Beta mixture modeling revealed that EcoGII-treated nuclear DNA was best described by a single component centered at 24% adenine methylation, whereas EcoGII-treated mtDNA resolved into two components, a low methylation component centered at 4.8% adenine methylation and a high methylation component centered at 69.3% adenine methylation (Fig. 1D).

Nuclear and mitochondrial methylation distributions in the absence of EcoGII treatment were each best described by a single component centered at 4.1 and 6.1%, respectively.

For quantification, we binned mtDNA molecules into low and high methylation populations using a threshold set at the 99th percentile of the no-EcoGII mitochondrial distribution, corresponding to 15.5% methylated adenines (Fig. 1E). This threshold was supported by similar estimates from a two-component Gaussian mixture model boundary of 16.8% and residual zero-crossing value of 14.5%. The majority (87.1%) of mitochondrial DNA molecules fell within a low-methylation group, while a minority (12.9%) formed a highly methylated group (Fig. 1F). This all-or-nothing behavior where mitochondrial genomes preferentially occupy discrete packaging states is consistent with mtFiber-seq mapping of human Hela mitochondrial genomes, which also showed all-or-none global mtDNA compaction, with most nucleoids occupying an inaccessible state due to TFAM binding.

Because adenines are sparsely and non-uniformly distributed across the mitochondrial genome, raw adenine methylation calls were converted into single base-level accessibility probabilities using a previously described SAMOSA hidden Markov model (HMM) framework^19^. Consistent with the per-molecule methylation distributions, modeled mitochondrial DNA accessibility patterns mirrored the bimodal methylation states, with most molecules exhibiting broadly low accessibility and a minority in a more accessible state (Fig. 1G, Fig. S1, Fig. S2A). However, molecules in the high-methylation/accessibility group were not uniformly accessible across the entire genome. Sorting these molecules by accessibility at specific anchor positions revealed at least three accessibility patterns: universally accessible molecules; molecules with a short, sharply defined footprint centered around position 222 bp; and molecules with an extended footprint spanning the entire D-loop (Fig. 1H-I). The D-loop is a non-coding regulatory region with dense transcription-associated regulatory elements known to have high levels of protein occupancy and the potential to form a triple-stranded displacement loop structure through the incorporation of 7S DNA. The focal footprint at position 222 bp coincides with conserved sequence block I (CSB-I), the site of the 3’ end of 7S^20^. By contrast, the larger footprint spans the full length of 7S DNA which extends from approximately 16,105 bp to 191 bp. Analysis of footprint size and position revealed two prominent footprints <80 bp beginning near 16,080 bp at the mitochondrial termination associated sequences (TAS)-proximal, 3’ end of 7S DNA and footprints: a 40 bp footprint beginning near 16,360 bp as well as a longer 720-800 bp footprint beginning near 16,080 bp and spanning the D-loop (Fig. S2C).

In addition to these broad domains, we observed 33 smaller accessibility peaks that resolved into discrete, short footprints when viewed locally (Fig. S2B). Peaks centered around positions 222 bp and 425 bp coincided with previously characterized TFAM binding sites at CSB-I and the light-strand promoter (LSP), respectively (Fig. 1J). In addition, six peaks occurred within 10 bp of high affinity TFAM binding sites previously identified by mtFiber-seq in *in vitro* reconstituted mitochondrial nucleoids^14^. Three of these, at positions 2,575 bp, 5,282 bp, and 13,386 bp, ranked among the top ten highest affinity. Two peaks, at positions 425 bp and 3,561 bp, occurred within 10 bp of the TFAM high affinity sites in the top 5% genome-wide in an *in vitro* TFAM-binding array assay^15^. Additional sites include a footprint at position 3,238 bp which coincides with a canonical mitochondrial transcription termination factor 1 (MTERF) binding site (Fig. S2D). Pairwise analysis of footprint co-occurrence, stratified by global molecule accessibility, identified 78 correlated pairs (Fig. S2E). Notably, of these, 29 pairs are of peaks separated by more than 3kb, suggesting that local protection could be coordinated across long distances within individual mitochondrial genomes.

Thus, single-molecule accessibility mapping preserves both the global packaging state of individual molecules and the regional accessibility features within molecules, revealing organizational states that would be obscured in population-averaged accessibility profiles.

### Nanopore mtSAMOSA recapitulates molecule-level mtDNA accessibility heterogeneity

EcoGII-treated, wild-type HEK293T mitochondrial DNA was also profiled with Oxford Nanopore sequencing. Nanopore sequencing provided an orthogonal, long-read sequencing readout with the advantages of real-time analysis and lower DNA input requirements. Similar to PacBio sequencing, Nanopore adenine methylation detection revealed a graded distribution of per molecule nuclear DNA methylation in EcoGII-treated samples, whereas EcoGII-treated mitochondrial genomes separated into two distinct mitochondrial populations (Fig. 2A). Together, with the PacBio-based methylation profiles, these results demonstrate that mtDNA accessibility can be profiled with either long read sequencing platform.

**Figure 2.**
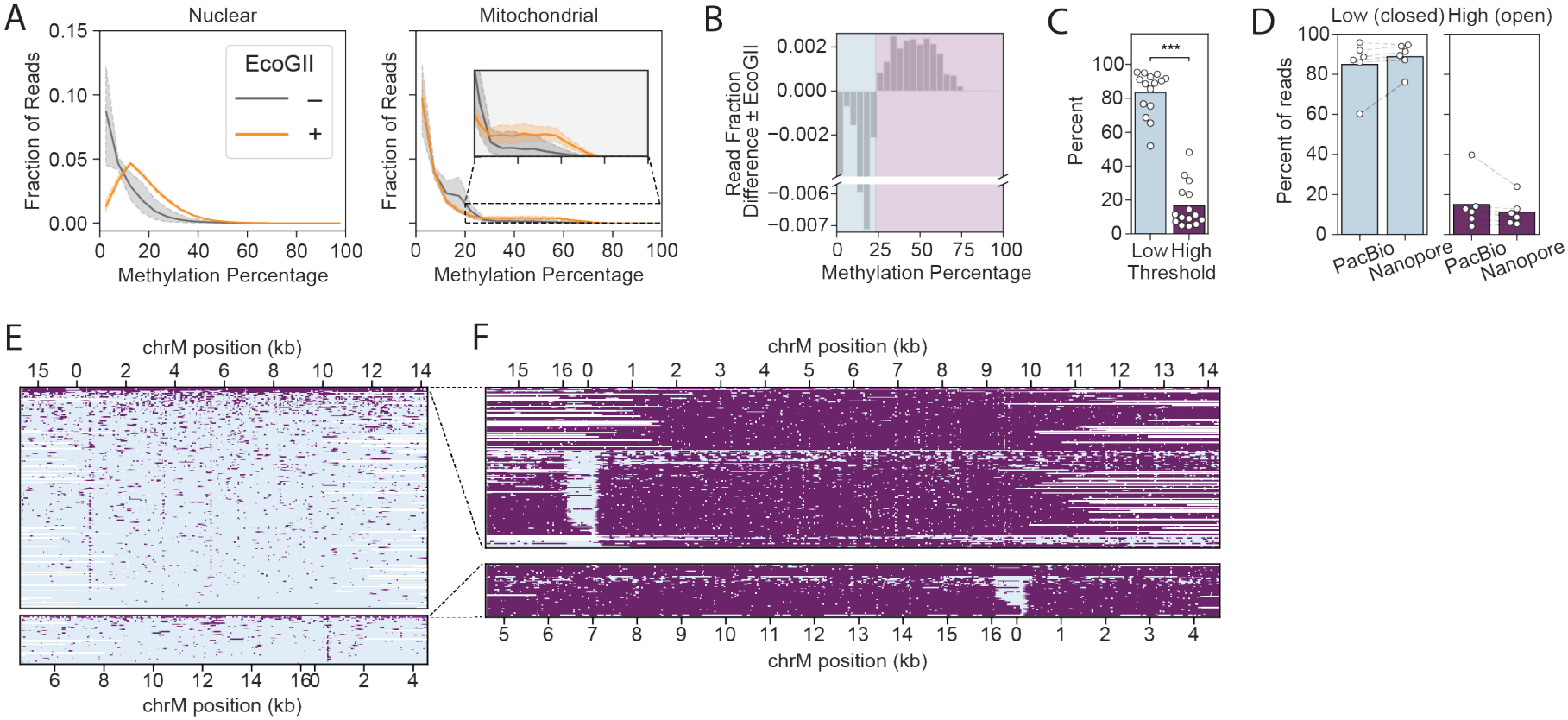
– Nanopore mtSAMOSA recapitulates molecule-level mtDNA accessibility heterogeneity. A) Distribution of methylated adenine percentage per molecule for mitochondrial and nuclear Nanopore reads with and without EcoGII treatment. Inset shows the high-methylation subpopulation of EcoGII-treated mtDNA reads. **B)** Residual distribution generated by subtracting no-EcoGII from EcoGII-treated mitochondrial methylation distributions. A threshold of 23.4% adenine methylation, defined as 99th percentile of the no-EcoGII distribution, separates low-methylation molecules on the left from high-methylation molecules on the right. **C)** Percentage of EcoGII-treated mtDNA molecules classified as low- or high-methylation using the 23.4% methylated adenines threshold. Points represent individual, biological replicates. Bars show the mean percentage of molecules. n=15 paired biological replicates, P=6.10e-05 by Wilcoxon signed-rank test. **D)** Comparison of PacBio- and Nanopore-derived classification of EcoGII-treated mtDNA molecules into high- and low-methylation states. Mean low-methylation percentages were 88.8% for Nanopore and 85.0% for PacBio, whereas mean high-methylation percentages were 11.2% for Nanopore and 15.0% for PacBio. The percentage of molecules assigned to each category did not differ significantly between platforms. Low-methylation: n=6 paired biological replicates, P=0.062, high-methylation: n=6 paired biological replicates, P=0.062 by Wilcoxon signed-rank test. **E)** Nanopore single-molecule accessibility heatmaps after conversion of adenine methylation calls to base-level accessibility probabilities using a HMM. Rows represent individual mtDNA molecules with a length of at least 12kb. Columns represent mitochondrial genome position. Purple indicates accessible DNA, whereas light blue indicates inaccessible DNA. Libraries linearized with BamHI and NheI are shown separately, providing complimentary coverage across different restriction enzyme cut sites. **F)** Accessibility heatmap of high-methylation mtDNA molecules, sorted by anchor position, 106 bp.

To classify Nanopore mtDNA molecules into high- or low-methylation states, the methylation threshold was set at the 99th percentile of the no-EcoGII mitochondrial distribution, corresponding to 23.4% of methylated adenines (Fig. 2B). This threshold was supported by a similar estimate from the residual zero-crossing value of 23.7%. Applying this threshold classified 16.6% of mtDNA molecules as highly methylated and 83.4% as lowly methylated (Fig. 2C). Comparison of Nanopore and PacBio derived low- and high-methylation classifications showed no significant difference between platforms (Fig. 2D). Therefore, Nanopore sequencing quantitatively reproduced the EcoGII-accessible and -inaccessible mtDNA populations observed with PacBio sequencing.

Nanopore methylation calls were also converted into single-molecule accessibility probabilities across mitochondrial genomes using the same HMM. Again, similar to PacBio sequencing, Nanopore accessibility heatmaps revealed high molecule-to-molecule variation, with the population of wild-type HEK293T mtDNA separating into broadly inaccessible and broadly accessible populations (Fig. 2E). Because restriction enzyme linearization of mtDNA molecules in library preparation results in reduced coverage near the linearization site, library preparations were generated with either NheI or BamHI, whose different cut sites provided complementary coverage across the entire mitochondrial genome. Within the EcoGII-accessible population, anchor position sorting revealed regional footprints, recapitulating that broadly accessible mtDNA molecules are not uniformly accessible but contain reproducible, local accessibility features (Fig. 2F).

### Strand-separated PacBio sequencing distinguishes uracil-containing mismatches from double-stranded C-to-T edits

Next, a base editor system was used to benchmark PacBio mismatch detection on mtDNA. This mismatch-detection strategy was then applied to characterize the kinetics by which a base editor-generated, single-stranded deamination event is converted to a double-stranded edit. A split DddA-derived cytosine base editor (DdCBE) fusion containing an uracil glycosylase inhibitor (UGI) was used to target *MT-ND5* and generate a defined uracil-guanine mismatch at position 13,493 bp, which is converted to a double-stranded C>T edit following replication (Fig. 3A). PacBio sequencing retains strand-resolved information across repeated polymerase passes over the forward and reverse strands, enabling detection of single-base substitutions confined to one strand of an mtDNA molecule, in addition to detecting double-stranded edits. Across 3 days of base editor induction, the rates of single-stranded deaminations and double-stranded edits followed distinct trajectories.

**Figure 3.**
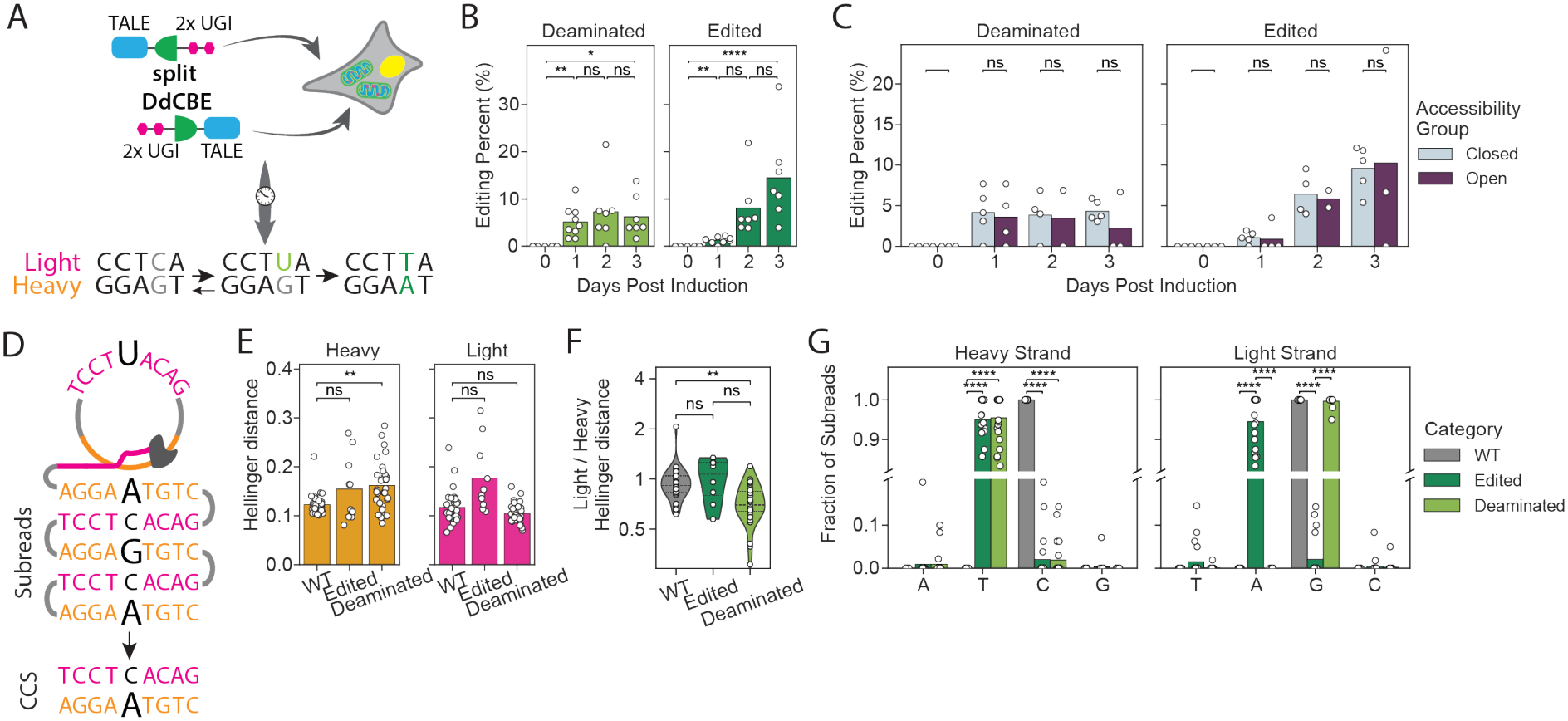
**– Strand-separated PacBio sequencing distinguishes uracil-containing mismatches from double-stranded C-to-T edits**. **A)** Schematic of split DdCBE targeting MT-ND5. The TALE-guided DdCBE-UGI fusion generates a defined uracil-guanine mismatch at 13,493 bp of the mitochondrial genome and produces a single-stranded deamination intermediate that can be converted into a double-stranded C-to-T edit. **B)** Quantification of deamination (left) and edit (right) rates across 3 days after DdCBE induction by treatment with 5 µM CHIR99021. Dots represent individual biological replicates, and bars represent group means. Deaminated (n=8, 9, 7, and 7 biological replicates for days 0, 1, 2, and 3 respectively; P=0.010 by one-way ANOVA) and edited (P=5.58e-5 by one-way ANOVA) molecules showed a significant increase across days. For deamination rates, there was a significant increase from day 0 to day 1 (P=0.00954), whereas the other day-to-day pairs did not reach significance (P=1 for day 1 vs. 2, P=1 for day 2 vs. 3 by Welch’s two sample t-test with Holm correction). For edit rates, there was a significant increase from day 0 to day 1 (P=0.00254), whereas the other day-to-day pairs did not reach significance (P=0.0600 for day 1 vs. 2, P=0.173 for day 2 vs. 3 by Welch’s two sample t-test with Holm correction). **C)** Single-stranded deaminations (left) and double-stranded edits (right) were compared between open and closed accessibility groups over induction time. Neither deaminated (n=4 biological replicates, P=1 for day 1; n=2, P=1 for day 2; n=3, P=1 for day 3 by paired t-test with Holm correction) nor edited (n=4 biological replicates, P=1 for day 1; n=2, P=0.196 for day 2; n=3, P=1 for day 3 by paired t-test with Holm correction) molecules showed a significant enrichment on open or closed molecules. The effect of accessibility decreased over time for edited molecules (P=0.00832 by slope test from OR regression with Holm correction), where the trend was not significant for deaminated molecules (P=0.0553 by slope test from OR regression with Holm correction). **D)** Schematic of PacBio subread analysis. Multiple sequencing polymerase passes over the same molecule are collapsed into a CCS read. At uracil-containing positions, wobble base pairing can generate mixed subread calls that are obscured at the consensus sequence level. **E)** Hellinger distance for subread composition at DdCBE target site for wild-type, edited, and deaminated molecules, stratified by strand. Dots represent sample-level means. Heavy-strand deaminated molecules showed increased Hellinger distance relative to wild type (n=23 biological replicates, P=0.00148 by Wilcoxon signed-rank test with Holm correction), whereas heavy-strand edited molecules showed a non-significant increase (n=9 biological replicates, P=0.250 by Wilcoxon signed-rank test with Holm correction). Neither light strand edited molecules (n=9 biological replicates, P=0.0547 by Wilcoxon signed-rank test with Holm correction) nor deaminated molecules (n=23 biological replicates, P=0.445 by Wilcoxon signed-rank test with Holm correction) showed a significant difference in Hellinger distance relative to wild-type. **F)** Light-to-heavy strand Hellinger distance ratios for wild-type (n=7 biological replicates), edited (n=8 biological replicates), and deaminated molecules (n=23 biological replicates), pooled across all induction days. Ratios per molecule were calculated to quantity strand-asymmetry in subread composition at the target site. Deaminated molecules showed a lower ratio compared to wild-type molecules (P=0.00255 by Wilcoxon signed-rank test with Holm correction), whereas edited molecules did not differ significantly from wild-type (P=0.813 by Wilcoxon signed-rank test with Holm correction) or deaminated molecules (P=0.219 by Wilcoxon signed-rank test with Holm correction). **G)** Subread base composition at the target site for wild-type, edited, and deaminated molecules, stratified by strand. Dots represent median subread base proportions for each biological replicate. Bars represent mean values. On the heavy strand, edited and deaminated molecules showed increased T and decreased C relative to wild-type molecules (WT vs. edited: n=22 biological replicates, P=0.000001 for T and C by Wilcoxon signed-rank test with Holm correction; WT vs. deaminated: n=22 biological replicates, P=0.000001 for T and C by Wilcoxon signed-rank test with Holm correction). Edited and deaminated molecules did not differ significantly for T and C (T: n=21 biological replicates, P=0.842 by Wilcoxon signed-rank test with Holm correction; C: n=21 biological replicates, P=0.888 by Wilcoxon signed-rank test with Holm correction). On the light strand, edited molecules showed increased T and decreased C relative to wild-type and deaminated molecules (WT vs. edited: n=22 biological replicates, P=0.000001 for T and C by Wilcoxon signed-rank test with Holm correction; edited vs. deaminated: n=21 biological replicates, P=0.000002 for T and C by Wilcoxon signed-rank test with Holm correction). Wild-type and deaminated molecules did not differ significantly for T (n=22 biological replicates, P=1 by Wilcoxon signed-rank test with Holm correction) and C (n=22 biological replicates, P=0.180 by Wilcoxon signed-rank test with Holm correction). A and G did not differ significantly between editing states (P-values listed in Table S1). This restriction of subread bases to C and T is consistent with known uracil U:G and U:A pairings rather than nonspecific incorporation of other bases.

Single-stranded deaminations increased following induction and then plateaued and remained relatively stable, ranging from 4.93% to 9.50%, across the induction period (Fig. 3B). By contrast, double-stranded edits became detectable one day after the single-stranded deaminations, and increased across days, peaking at 16.36% on day 3. At off-target sites, single-stranded deamination rates also showed a small nonsignificant increase and plateau, ranging from 0.00156% on day 1 to 0.00197% on day 3, whereas double-stranded off-target edit rates did not significantly increase from day 0, indicating that off-target deaminations were not detectably converted into stable edits (Fig. S3A). The absence of a corresponding increase in off-target double-stranded edits, despite the observed off-target deaminations, may reflect TALE-mediated retention of the DdCBE-UGI fusion at the programmed site, inhibiting uracil glycosylase-mediated removal of the uracil before conversion to a double-stranded edit. The results demonstrate the ability of this approach to separate uracil formation from stable double-stranded editing as distinct stages of a time-dependent editing process.

The relationship between editing efficiency and mtDNA accessibility was assessed at a single-molecule level. MtSAMOSA revealed no significant change in accessibility of mtDNA molecules across the induction period (Fig. S3B). Neither single-stranded deaminations nor double-stranded edits showed significant difference between closed or open molecules over the induction period, and global accessibility state of an mtDNA molecule was unable to predict base editing outcome at the target site (Fig. 3C). However, open molecules had a higher off-target deamination rate than closed molecules (Fig. S3C,D). Off-target edit rates were not significantly different between open and closed molecules. Thus, molecule-level global accessibility was associated with off-target deamination but not with their conversion into stable double-stranded edits. Direct footprinting of the TALE-targeted DdCBE–UGI binding was not observed, suggesting that editor occupancy may be too brief relative to the EcoGII methylation window or insufficient to sterically block EcoGII methylation to be captured as a local accessibility feature (Fig. S3E).

Next, PacBio subreads were examined. Each Circular Consensus Sequence (CCS) collapses multiple polymerase passes over the same molecule into a single consensus sequence (Fig. 3D). Although CCS provides a high-confidence sequence and base quality scores, it can obscure ambiguous base-pairing at a uracil. Uracil allows either canonical or wobble base pairing, with guanine or adenine/inosine, respectively, which potentially generates different complementary base calls across individual passes at that position. On the other hand, stable wild-type or double-stranded edits should produce more uniform subread compositions. Subread-level analysis, therefore, should provide a method of detecting uracil-containing mismatches otherwise masked by CCS.

Consistent with this expectation, subread agreement at the target site varied by strand and target editing state (Fig. S3F). On the heavy strand, opposite the base editor-targeted cytosine, wild-type molecules showed the highest subread agreement percentage with nearly all molecules clustering near 100% agreement. Deaminated and edited molecules showed reduced agreement on a fraction of the sequenced molecules. This is consistent with the presence of uracil-containing molecules, including U:G and U:A base pairing in deaminated and edited populations, respectively, prior to thymine conversion by replication. On the light strand, wild-type molecules again and deaminated molecules showed high agreement, while edited molecules showed reduced agreement. One possible explanation for this light strand decrease is that a subset of edited molecules were not fully resolved into a T:A pair and contained a light-strand inosine paired opposite a heavy-strand uracil.

Hellinger distance was used as another means of quantifying agreement in subread distributions. Each value compares the observed subread base composition at a position to the composition expected from the same molecule, so that divergence is scored against each molecule’s own background error profile. Heavy strand deaminated molecules showed increased Hellinger distance relative to wild-type molecules, indicating that their subread distributions were more divergent from the wild-type state, which is consistent with the strand-specific signature of a uracil containing template (Fig. 3E). Heavy strand edited molecules also showed increased Hellinger distance compared to wild-type molecules, although this comparison was not significant. Light strand deaminated molecules did not show increased Hellinger distance, whereas light strand edited molecules exhibited an increase relative to wild-type molecules, which is consistent with the observed reduced subread agreement.

Thus, deaminated molecules exhibited a specific heavy-strand subread signature. Light-to-heavy strand Hellinger distance ratios further resolved this strand asymmetry at the single-molecule level. Deaminated molecules showed lower light-to-heavy strand ratios than wild-type molecules across all induction days (Fig. 3F). On the other hand, because edited molecules showed increased Hellinger distance for both heavy and light strands, ratios for edited molecules were not significantly different from either wild-type or deaminated molecules. This selective shift in deaminated molecules is consistent with strand-biased subread heterogeneity produced by uracil wobble pairing rather than the stable G:C pairing in wild-type molecules.

Subread base composition further supported this model. Uracil on the heavy strand, resulting in pairings of U:A and U:G, should result in the incorporation of C and T bases rather than nonspecific misincorporation of bases. Consistent with this expectation, heavy strand subread base calls for edited and deaminated molecules were restricted to C and T base proportions (Fig. 3G). Notably, on the light strand, while the majority of heavy strand edited molecules were called as T, a small fraction were called as C and A. The presence of these C and A base calls can be explained by a subset of edited molecules retaining a light strand inosine opposite a heavy strand uracil before resolution to a stable T:A edit. Together, these results show that strand-resolved PacBio sequencing distinguishes uracil-containing mismatches from double-stranded edits, with subread concordance evidence supporting wobble-like base pairing at the deaminated intermediates.

### MtDNA contains strand-biased, single-stranded mismatches associated with accessibility state

Building on the demonstration that strand-resolved PacBio sequencing could distinguish a defined mtCBE-induced mismatch from double-stranded mutations, single-stranded mismatches and double-stranded mutations were next profiled across native mtDNA in wild-type HEK293T cells. First, double-stranded variants were examined across mitochondrial and nuclear sequences.

Nuclear mitochondrial DNA segments (NUMTs) provided chrM-homologous sequences outside the mitochondrial context. The distributions of double-stranded variants per base were broadly similar between the DNA sources (Fig. 4A). Median per molecule variant burden also did not differ significantly between mtDNA and NUMT sequences (Fig. 4B).

**Figure 4.**
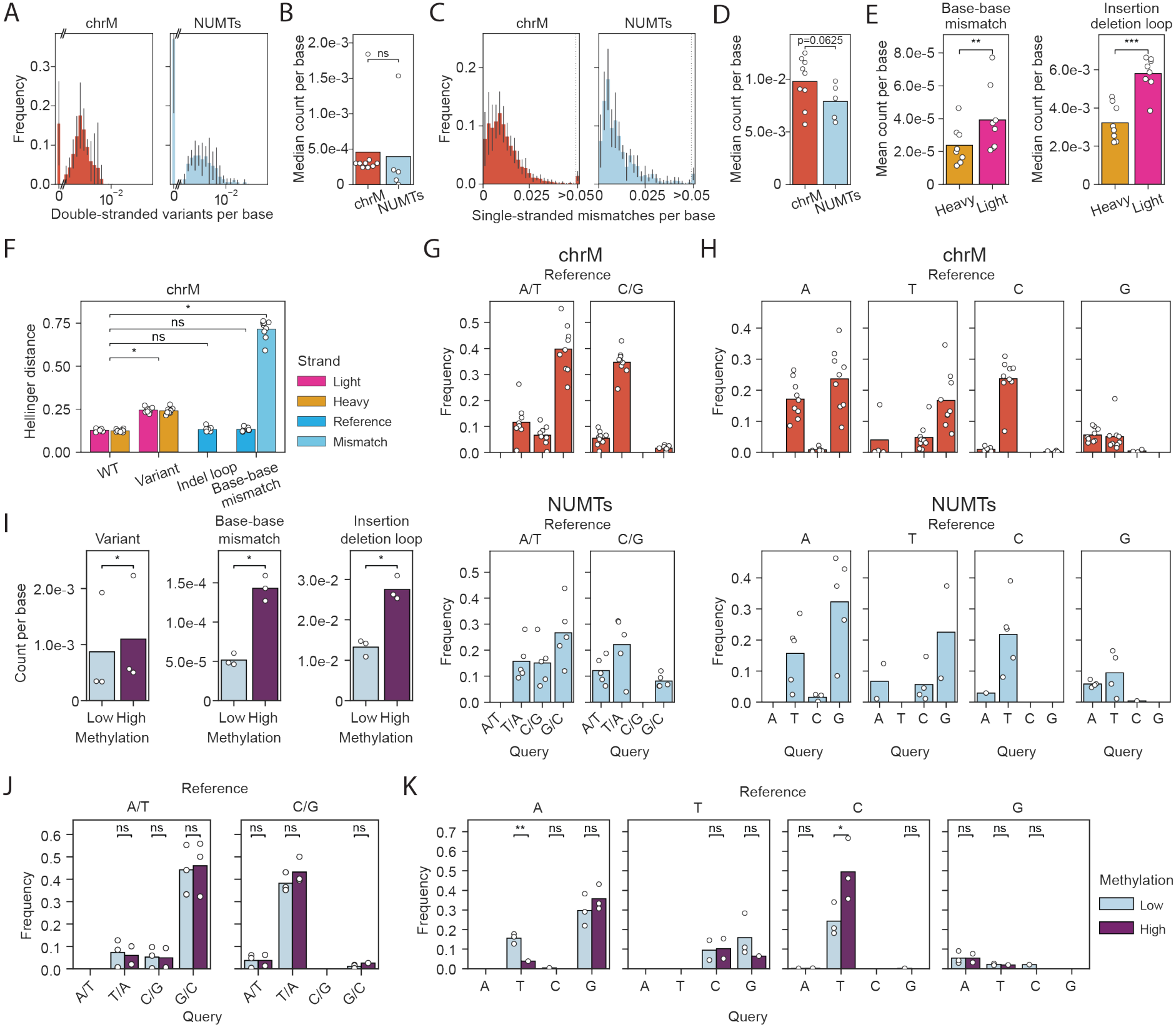
– Native mtDNA contains strand-biased, single-stranded mismatches associated with accessibility state. A) Per-molecule distributions of double-stranded variants per base in native mtDNA and nuclear DNA (aligned to NUMT regions). **B)** Median double-stranded variant count per base per molecule for DNA sources shown in (A). Native mtDNA and NUMT DNA did not differ significantly (n=5 paired replicates, P=0.625 by Wilcoxon signed-rank test). **C)** Per-molecule distributions of single-stranded mismatches per base in native mtDNA and nuclear NUMT DNA. **D)** Median single-stranded mismatch count per base per molecule for DNA sources shown in (C). Native mtDNA showed a higher median single-stranded mismatch burden than NUMT DNA but did not reach significance (n=5 paired replicates, P=0.0625 by Wilcoxon signed-rank test). **E)** Strand-specific burden of base-base mismatches and insertion deletion loops (IDLs) in native mtDNA. Both base-base mismatches and IDLs were enriched in the light strand compared to the heavy strand (base–base mismatches: n=9 biological replicates, P=0.00121 by paired t-test; IDLs: n=9 biological replicates, P=2.16e-5 by paired t-test). Dots represent the mean (base-base mismatches) and median (IDL) count per base per molecule for each biological replicate. **F)** Hellinger distances in mtDNA for subread composition, stratified by strand and variant or mismatch type. Dots represent sample-level means. Double-stranded variants had a higher mean Hellinger distance relative to wild type variants on both heavy and light strands (n=9 biological replicates, P=0.0156 by Wilcoxon signed-rank test with Holm correction). No significant difference between strands was detected at wild-type (n=9 biological replicates, P=0.406 by Wilcoxon signed-rank test with Holm correction) or double-stranded variant positions (n=9 biological replicates, P=0.570 by Wilcoxon signed-rank test with Holm correction). At IDLs, Hellinger distances for nucleotides opposite gaps did not differ significantly from wild-type positions (n=9 biological replicates, P=0.148 by Wilcoxon signed-rank test with Holm correction). At base-base mismatches, the strand containing the mismatch relative to reference showed a significant increase in Hellinger distance compared to wild type (n=9 biological replicates, P=0.0156 by Wilcoxon signed-rank test with Holm correction), whereas the reference-matching strand showed no difference (n=9 biological replicates, P=0.148 by Wilcoxon signed-rank test with Holm correction). Hellinger distances were also significantly higher on the mismatch-containing strand than on the reference-matching strand (n=9 biological replicates, P=0.0117 by Wilcoxon signed-rank test with Holm correction). **G-H)** Template to query base substitution spectra for **(G)** double-stranded substitution variants and **(H)** single-stranded base-base mismatches in mtDNA (above) and NUMTs (below). Dots represent individual biological replicates and bars represent group means. Statistical analysis is shown in Fig. S5I-J. **I)** Comparison of double-stranded variant, base-base mismatch, and IDL burden in EcoGII-treated low- and high-methylation mtDNA molecules. High-methylation molecules carried higher mean burdens of double-stranded variants (n=3 biological replicates, P=0.0304 by paired t-test), base-base mismatches (n=3 biological replicates, P=0.0136 by paired t-test), and IDLs (n=3 biological replicates, P=0.0391 by paired t-test). **I-J)** Template to query base substitution spectra for **(I)** double-stranded substitution variants and **(J)** single-stranded base-base mismatches in mtDNA stratified by EcoGII methylation state. For each template, dots represent per biological replicate fraction substitution variant or base-base mismatch calls assigned to each template-query base substitution among low- or high-methylation molecules. For double-stranded variants, no substitution identity differed significantly between methylation states (n=3 paired biological replicates). For single-stranded base-base mismatches, A>T mismatches were less frequent in high-methylation than low-methylation molecules (n=3 paired biological replicates, P=0.00546 by paired t-test), and C>T mismatches were more frequent in high-methylation than low-methylation molecules (n=3 paired biological replicates, P=0.00413 by paired t-test). No other mismatch identities were significant. All other p-values by paired t-test listed in Table S1.

Single-stranded mismatches, by contrast, showed a different pattern across DNA sources. Per base mismatch rates in mtDNA and NUMT DNA were observed at rates of more than one order of magnitude higher than corresponding double-stranded variants (Fig. 4C-D). Mismatch burden was also higher in mtDNA compared to NUMTs although it did not reach significance (Fig. 4D). These results are consistent with a model in which endogenous single-stranded mismatches represent transient intermediates that may be repaired or resolved, during replication, into stable double-stranded variants, with a higher burden of such mismatches in the mtDNA.

Single-stranded mismatches were further separated into base-base mismatches and insertion-deletion loops (IDLs). Base-base mismatches were defined as non-Watson-Crick base pairs, whereas IDLs were defined as positions at which a nucleotide was present on one strand but absent from the opposing strand. IDLs were the predominant single-stranded mismatch class and showed a distribution pattern similar to that of single-stranded mismatches overall (Fig. S4A-B). There was no significant difference in IDL or base-base mismatch burden between mtDNA and NUMT DNA (Fig. S4C-D).

Both base-base mismatches and IDLs showed significant enrichment on the mitochondrial light strand relative to the heavy strand (Fig. 4E). The light strand is the principal coding strand, containing the sense sequences of the majority of mitochondrial rRNAs, tRNAs, and mRNAs, whereas the heavy strand serves as the primary template for their transcription. The bias of single-stranded mismatches on the strand not used as the transcription template further argues against random sequencing errors as the primary source of these mismatch calls. Rolling average profiles across the mitochondrial genome in mtDNA revealed no single locus or regional hotspot that explained either their overall frequencies or light-strand bias (Fig. S4E-F).

Following the observation that mtCBE-induced base-base mismatches increased Hellinger distance on the mismatch bearing strand, the same subread composition framework was applied to wild-type mtDNA variant and mismatch classes (Fig. 4F). In mtDNA, double-stranded variants showed higher Hellinger distances compared to wild-type positions on both the heavy and light strands without strand asymmetry. At IDLs, Hellinger distance was calculated for the nucleotide opposite an missing nucleotide. Similarly, these IDL-associated bases did not show a difference in Hellinger distance compared to wild-type bases. By contrast, base-base mismatches showed an increase in Hellinger distance on the mismatch-bearing strand relative to the reference-matching strand and wild-type positions. These results suggest that base-base mismatches carry a quantifiable strand-specific subread composition signature.

Mitochondrial light and heavy strands display a G/C composition asymmetry, with the heavy strand disproportionately enriched in guanines relative to the light strand. This compositional difference may create strand-specific biases towards secondary-structure formation and contribute to the observed IDL strand asymmetry. G-quadraplexes (G4s) can present physical barriers to DNA polymerases and increase polymerase stalling, and G4s in the mtDNA control region and D-loop play a critical regulatory role in mitochondrial gene expression and mtDNA replication. Predicted G4 motifs were therefore examined as a sequence context associated with IDLs. In mtDNA, IDLs were enriched in predicted G4 motifs relative to non-G4 sequences on both heavy and light strands with stronger enrichment on the light strand (Fig. S4G). In NUMTs, IDLs were instead depleted within predicted G4 motifs, and mtDNA showed greater G4-associated IDL enrichment than NUMTs for both strands. These results suggest that IDLs in mtDNA are associated with G4 proximity.

Mitochondrial double-stranded substitution variants showed a mtDNA depletion of C/G>G/C substitutions relative to nuclear DNA (Fig. 4G, S5H). Additionally, A/T>G/C and C/G>T/A double-stranded substitutions were also frequently observed. Single-stranded base–base mismatches showed a partially overlapping reference-to-query pattern, with frequent C>T, A>G, A>T, and T>G mismatch identities in mtDNA, although no base-base mismatch identity differed significantly between mtDNA and NUMTs after correction (Fig. 4H, S5I). The overlap in reference-to-query signatures between single-stranded mismatches and double-stranded variants, particularly the shared C>T and A>G substitutions, is consistent with a model in which a subset of base-base mismatches may be converted to fully double-stranded variants. However, the nuclear enrichment of C/G>G/C double-stranded variants, despite the similar frequencies of G>C and C>G mismatches in mtDNA and NUMTs, suggest these specific base-base mismatches are less likely to persist or undergo conversion to double-stranded variants in mtDNA than NUMT-aligned nuclear DNA.

Finally, mismatch and variant burdens were examined in relation to mtDNA accessibility. Accessible molecules with higher levels of EcoGII-methylation also carried higher levels of all three features than low EcoGII-methylation molecules (Fig. 4I). Double-stranded variants increased approximately 1.3-fold, single-stranded base-base mismatches increased approximately 2.8-fold, and single-stranded IDLs increased approximately 2.1-fold in high-methylation molecules relative to low-methylation molecules. Template-to-query substitution identities, stratified by low- and high-methylation states, showed no significant shift in double-stranded substitution variant patterns between methylation states (Fig. 4J). However, base-base mismatch patterns showed a decrease in A>T and an increase in C>T mismatch frequency in high-methylation molecules relative to low-methylation molecules (Fig. 4K). Together, these results indicate that native mtDNA mismatches are associated with an open, accessible mtDNA state and that mtDNA accessibility states have distinct mismatch-identity patterns, linking mtDNA accessibility to both mismatch burden and composition.

## DISCUSSION

This study establishes an amplification-free, single-molecule framework for concurrently resolving mitochondrial genome accessibility and strand-specific mutation patterns across individual, full-length mtDNA molecules. By coupling adenine methyltransferase footprinting to long read sequencing, mtSAMOSA simultaneously captures two features that have been largely measured in isolation: the physical organization of mitochondrial genomes and the distribution of double- and single-stranded mutations carried by those same genomes.

In HEK293T cells, we found that the majority of mtDNA molecules occupied a broadly inaccessible state, with a smaller population of highly accessible molecules containing reproducible regional footprints. The observed bimodal accessibility distribution is consistent with a switch-like mode of mitochondrial genome packaging. Unlike nuclear chromatin, in which accessible and inaccessible regions are interspersed across the same DNA molecule, most mitochondrial genomes were either broadly protected against or broadly accessible to EcoGII methyltransferase. This organization is consistent with TFAM-dominated nucleoid compaction operating across the entire mtDNA molecule rather than only through local regulatory elements. However, local inaccessible footprints within the broadly accessible population indicate that local protection can exist even without global nucleoid compaction. Protection from methylation at the D-loop and MTERF-associated regions is consistent with local transcriptional and regulatory protein occupancy within otherwise accessible genomes, and distinct D-loop footprints may reflect multiple regulatory and molecular configurations. The smaller, focal footprint at CSB-I may reflect protein occupancy associated with transcription termination or replication initiation, whereas the larger footprint across the D-loop may indicate the presence of a triple-stranded displacement loop. The distinct accessibility patterns may reflect different mitochondrial transcription or replication states. We also observed long-range associations of more than 3kb between footprints on individual mtDNA molecules, which suggest that protein occupancy across distant sites may be coordinated within individual nucleoids. Thus, global mtDNA compaction and local regulatory protein occupancy and structure appear to represent distinct layers of mitochondrial genome organization.

The concordance in accessibility findings between PacBio and Nanopore platforms provides a technical extension of mtSAMOSA. Despite their different chemistries and computational methods of inferring adenine methylation, both platforms recovered the same proportion and segregation of inaccessible and accessible mitochondrial genomes in HEK293T cells. This agreement validates that the findings result from real heterogeneity in EcoGII-methylated mtDNA molecules rather than any sequencing or methylation-calling artifact. Furthermore, the two platforms offer complementary strengths. While PacBio sequencing offers high-fidelity sequences and strand separated analysis, Nanopore sequencing provides lower DNA input requirements and a more experimentally accessible workflow, enabling extension of mtSAMOSA to primary samples for which mtDNA can be limited. This broadens the range of sample types in which native mtDNA accessibility can be studied.

We used a mitochondrial base editor to introduce deamination at a defined site. At this site, we found that we could reliably detect both single-stranded mismatches and double-stranded variants. Single-stranded mismatches at the target site sharply increased and then plateaued, whereas double-stranded edits continuously accumulated over the course of the induction period. These different trajectories support a model in which lesion formation and conversion to double-stranded mutation are temporally distinct processes. The plateau in deamination rates may represent a steady-state of ongoing deamination balanced by depletion through replication, repair, or mtDNA turnover. On the other hand, the continued increase in double-stranded edits is consistent with progressive conversion of these deaminations into double-stranded edits, likely through replication. Additionally, this distinction suggests that previously reported PCR-based measurements of these mitochondrial base editors may be artificially high. During PCR amplification, U:G intermediates can be converted into and misclassified as T:A edits, resulting in an overestimation of double-stranded edits.

Having established that uracil-containing mismatches and double-stranded edits were kinetically separable, the base editor system then provided a defined substrate for determining if uracil-containing single-stranded mismatches could be detected at the level of the sequencing polymerase. Analysis of PacBio subreads revealed that base calls from individual polymerase passes, before generation of the final consensus sequence, were more heterogeneous at the base editor target site in uracil-containing molecules than wild-type molecules. This is consistent with wobble-base pairing behavior at the uracil. Subread analysis, therefore, may provide an additional strategy for differentiating damaged or modified base pairs from canonical base pairs in native DNA.

Application of the single- and double-stranded variant detection strategy to HEK293T cells revealed a pattern of endogenous single-stranded mismatches distinct from that of double-stranded variants. Single-stranded mismatches were more abundant than double-stranded variants, consistent with their representing a transient, dynamic pool of lesions that may be repaired, degraded through mtDNA turnover, or converted into stable double-stranded variants through replication.

Finally, the enrichment of single-stranded mismatches and double-stranded variants on broadly accessible molecules connects mtDNA accessibility and nucleoid architecture with mitochondrial mutation burden. The enrichment was highest for single-stranded base-base mismatches, suggesting that transient single-stranded mutational intermediates are particularly enriched on mtDNA molecules in the open, accessible state. This association could reflect greater exposure to DNA damaging factors or replication-associated processes. In fact, deamination during prolonged single-stranded exposure during replication, as suggested by strand-asymmetric mutational gradients, may contribute to this to the elevated mismatch burden in transiently-accessible replicative mtDNA molecules^21^. The more moderate enrichment for double-stranded variants in accessible molecules may reflect a smaller population of single-stranded intermediates that get converted during replication, thereby resolving into double-stranded variants. However, the direction of the association between accessible mtDNA molecules and mismatch-variants cannot be determined. DNA damage could also alter accessibility by altering TFAM binding specificity and promoting mtDNA compaction^22^. Therefore, the link between mtDNA accessibility and damage could arise from 1) accessibility increasing the likelihood of mismatch formation, 2) mismatch accumulation altering mtDNA compaction and accessibility, or 3) both arising from a shared molecular state, such as mtDNA replication, transcription, or turnover.

## METHODS

Measurements were taken from distinct samples, not the same sample measured repeatedly.

### Construct cloning

PiggyBac-WRE-DdCBE-ND5.1 constructs pLW.087 and pLW.088 were cloned in two steps. 8x TCF-LEF response elements-DdCBE-ND5.1 fragments were polymerase chain reaction (PCR) amplified from pLW.067 and pLW.068. Then, PCR products were Gibson assembled (NEBuilder HiFi; New England Biolabs, NEB) into PiggyBac-TRE3G-puro and PiggyBac-TRE3G-blast backbones, respectively.

### Cell culture

HEK293T cells were maintained in DMEM with GlutaMax supplement (Thermo Fisher Scientific 10569010) and 10% heat-inactivated fetal bovine serum. For mitochondrial base editing experiments, stable cell lines expressing DdCBE-ND5.1 were constructed with Lipofectamine 3000 (Invitrogen) co-transfection of both DdCBE-ND5.1 halves and piggyBac transposase plasmids (pCMV-hyPBase) and selected with 5 µg/mL puromycin and 10 μg/mL blasticidin. DdCBE-ND5.1 expression was induced with the addition of 5 µM CHIR99021. Cells were collected after 0, 1, 2, and 3 days, and prepared for PacBio sequencing as described below.

### Mitochondrial isolation and permeabilization

HEK293T cells were dissociated with TrypLE Express (Thermo Fisher Scientific) and resuspended in cold PBS. 10 million cells were pelleted by centrifugation at 200g for 5 min at 4°C. Pellets were resuspended in 4 mL of cold cell lysis buffer (10 mM Tris, pH 7.5; 10 mM NaCl; 1.5 mM MgCl₂) and transferred to a pre-chilled 7 mL dounce homogenizer. Cells were allowed to swell on ice for 7.5 min.

Following swelling, 2M sucrose T10E20 buffer (10 mM Tris, pH 7.6; 1 mM EDTA, pH 8.0; 2 M sucrose) was added to achieve a final sucrose concentration of 250 mM. Cells were homogenized with 20 strokes using pestle A followed by 10 strokes with pestle B. Homogenates were centrifuged at 1,300g for 3 min at 4°C to pellet intact cells, nuclei, and debris. Supernatants were transferred to new tubes, and the spin was repeated. Mitochondria were pelleted by centrifugation at 18,000g for 15 min at 4 °C.

Pelleted mitochondria were resuspended in 100 µl of permeabilization buffer (20 mM Tris, pH 7.4; 70 mM potassium acetate; 250 mM sucrose; 0.25% Tween-20; 0.25% NP-40), incubated on ice for 10 min, and centrifuged at 18,000g for 15 min at 4 °C. Supernatants were aspirated and pellets were processed immediately.

### SAMOSA on mitochondrial DNA

MtDNA methylation follows an adapted SAMOSA-ChAAT protocol. Permeabilized mitochondria from ∼10 million cell equivalents were washed once in Buffer M (15 mM Tris-HCl pH 8.0, 15 mM NaCl, 60 mM KCl, 0.5 mM spermidine) and pelleted at 1,000g for 10 min at 4 °C. Pellets were resuspended in 200 µl Buffer M supplemented with 1 mM S-adenosylmethionine (SAM). 5 µl EcoGII methyltransferase (high concentration stock, 2.5E4U/mL; NEB) was added by gentle pipetting and incubated for 30 min at 37 °C, with supplementation of SAM to 2mM at 15 min. Unmethylated controls were similarly treated with Buffer M and SAM, without EcoGII.

Following methylation, samples were supplemented with 2.65 µl 10% SDS and 2.65 µl 20 mg ml⁻¹ Proteinase K (Qiagen) and incubated at 65 °C for 2-4 h until clear. DNA was purified by phenol:chloroform:isoamyl alcohol extraction (25:24:1, v/v) and centrifugation at maximum speed for 2 min at room temperature. The aqueous phase was transferred to a new tube and DNA was precipitated by addition of 0.1× volume 3 M sodium acetate, 1 µl GlycoBlue (Thermo Fisher Scientific), and 3× volume ice-cold 100% ethanol. Samples were incubated overnight at −20 °C. DNA was spun at maximum speed for 30 min at 4 °C, washed with 70% ethanol, air dried, and resuspended in nuclease-free water. DNA concentrations were determined by Qubit dsDNA Assay HS Kit (Thermo Fisher Scientific).

### Preparation of Pacbio SMRT libraries

DNA samples were linearized using 3 μl of either BamHI-HF or NheI-HF (NEB) in rCutSmart Buffer. Reactions were supplemented with 3 μl of XmaI (NEB) to digest nuclear DNA and 3 μl of RNase A (10 mg/mL, Thermo Fisher Scientific) in a final volume of 100 μl, adjusted with nuclease-free water. Reactions were incubated at 37°C for 1 hour. Following digestion, samples were purified by phenol:chloroform:isoamyl alcohol (25:24:1, v/v) extraction, and DNA was precipitated by adding 0.1× volume 3 M sodium acetate, 1 µl GlycoBlue (Thermo Fisher Scientific), and 3× volume ice-cold 100% ethanol. Samples were incubated overnight at −20°C. DNA pellets were recovered by centrifugation at maximum speed for 30 min at 4°C, washed with 70% ethanol, and air dried. DNA was resuspended in 50 μl of PacBio Elution Buffer and quantified using the Qubit dsDNA HS Assay Kit (Thermo Fisher Scientific). Linearization was confirmed by quantitative PCR using primers spanning restriction enzyme cut sites. Primer sequences are provided in Table S2.

Samples were prepared for PacBio SMRT sequencing according to manufacturer’s instructions. Library preparation includes DNA damage repair, end repair, ligation, and exonuclease cleanup steps. The DNA damage repair reaction was supplemented with 3 µl UGI (NEB) to inhibit removal of uracil. Samples were pooled and concentrated with 1x SMRTbell cleanup beads. Libraries were sequenced on the Sequel II system.

### Preparation of Oxford Nanopore libraries

Following purification of linearized mtDNA, samples were prepared for Oxford Nanopore sequencing using the Native Barcoding Kit 96 V14 with Long Fragment Buffer. Libraries were sequenced on the PromethION platform and basecalled using the super-accuracy model with 6mA modification calling enabled.

### Mismatch and variant calling from PacBio sequencing reads

Raw subread bam files were demultiplexed into individual sample bam files using lima with flag --same. Circular consensus sequences (CCS) were generated for each bam file using ccs with flags --by-strand and --hifi-kinetics and aligned using pbmm2 with flag --preset CCS to a modified hg38 reference genome. The modified hg38 contains a doubled chrM sequence to mimic the circular mitochondrial genome.

Single-stranded mismatches and double-stranded variants were called using a custom Python script. Specifically, alignments were parsed to extract base calls, quality scores, and mapping information. For each ZMW, forward and reverse strand reads were pairwise aligned using MUSCLE v3.8.31 and compared to identify mismatches and variants based on CIGAR operations. Mismatches and variants were annotated relative to the corrected reference sequence, which was dynamically updated to account for high-frequency, homoplasmic variants. Mismatches and variants were output in pandas dataframes stored as pickles.

### Hellinger distance and subread alignment

Each subread was aligned to the doubled chrM reference in both native and reverse-complement orientation using edlib v1.3.9 and assigned to whichever orientation gave the better alignment; subreads aligning equally well in both orientations, or with alignment identity below 0.7, were discarded. At each position of a CCS read, the A, T, C, G, and N calls of its aligned subreads were tabulated. Hellinger distance was computed between the observed subread base distribution P at a position and an expected distribution Q.

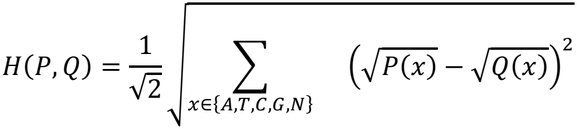

Q was estimated separately for each molecule, each strand, and each CCS base call, from all reference-aligned positions in that molecule and strand supported by at least five subreads, excluding called mismatch positions. Because Q derives from the same molecule and strand, Hellinger distance measures departure from each molecule’s own background error profile and per-molecule differences in polymerase error rate are internally controlled.

### Identification of 6mA methylation and accessibility footprinting

Pacbio CCS bam files were generated from demultiplexed bam files using ccs with flag --hifi-kinetics. PacBio CCS and Nanopore bam files were aligned using pbmm2 to a modified hg38 as described above. Custom Python scripts modified from the SAMOSA-ChAAT repository were used to extract kinetic information from PacBio aligned reads and infer chromatin accessibility at single base resolution. Outputs, including per-base adenine methylation and accessibility probabilities and per-molecule footprint locations and sizes, were used for downstream analysis.

### G-quadraplex prediction and IDL proximity analysis

G4-forming sequences were predicted in mtDNA and hg38 NUMT using qgrs-cpp^23^. To account for mtDNA circularity, the chrM reference was doubled as described above, and predictions beginning in the first copy were retained, preserving motifs spanning the junction.

IDL proximity was defined as the minimum distance from a detected IDL to the edge of a predicted G4 on either strand with overlapping IDLs assigned a distance of 0 bp. Distances were calculated circularly for mtDNA. IDL-G4 distances in chrM and NUMTs were compared against uniform background distributions comprising distances at every reference position in their respective regions.

## ACKNOWLEDGEMENTS

Work was supported by funding from the National Institute on Aging (R01AG092732), the Bachrach Family Foundation, and the UCSF Program for Breakthrough Biomedical Research. R.F.F. was supported by a Hillblom Center & Bakar Aging Research Institute fellowship. L.W. was supported by a CIRM postdoctoral fellowship. The Gladstone Bioinformatics Core provided support for analysis implementation. We would also like to thank Ke Wu, Megan Ostrowski, and Sean Wang for their assistance with the PacBio sequencing.

## AUTHOR CONTRIBUTIONS

Author contributions follow the CRedIT taxonomy (https://www.elsevier.com/researcher/author/policies-and-guidelines/credit-author-statement)

R.F.F: Conceptualization, Methodology, Investigation, Software, Writing, Visualization. L.W.: Methodology, Investigation.

N.G.: Methodology, Software. A.J.B.: Investigation.

V.R.: Methodology, Supervision.

S.L.S.: Conceptualization, Methodology, Writing, Supervision, Project administration, Funding acquisition.

## DATA AND CODE AVAILABILITY

Sequencing data associated with this study are available in the NCBI SRA (Bioproject PRJNA1545214).

https://www.ncbi.nlm.nih.gov/bioproject/1545214

Custom code used to process or analyze data from this study is available at: https://github.com/Shipman-Lab/mtSAMOSA.git

## SUPPLEMENTARY MATERIALS

Table S1. Statistical Details (accompanying excel file) Table S2. Primer Sequences (accompanying excel file)

Supplementary Figure 1. mtSAMOSA accessibility patterns are robust across HMM transition probabilities and read-length constraints.

Supplementary Figure 2. Local footprint analysis of broadly accessible mtDNA molecules reveals distinct protected configurations.

Supplementary Figure 3. DdCBE activity is a molecule-level property but not predicted by mtDNA accessibility.

Supplementary Figure 4. Native mtDNA mismatches are strand-specific and associated with G4 motifs.

