## Supplementary Figures for "A reserve pool of compacted mitochondrial DNA is protected against the accumulation of mutations"

* Corresponding author. Email: seth.shipman@gladstone.ucsf.edu

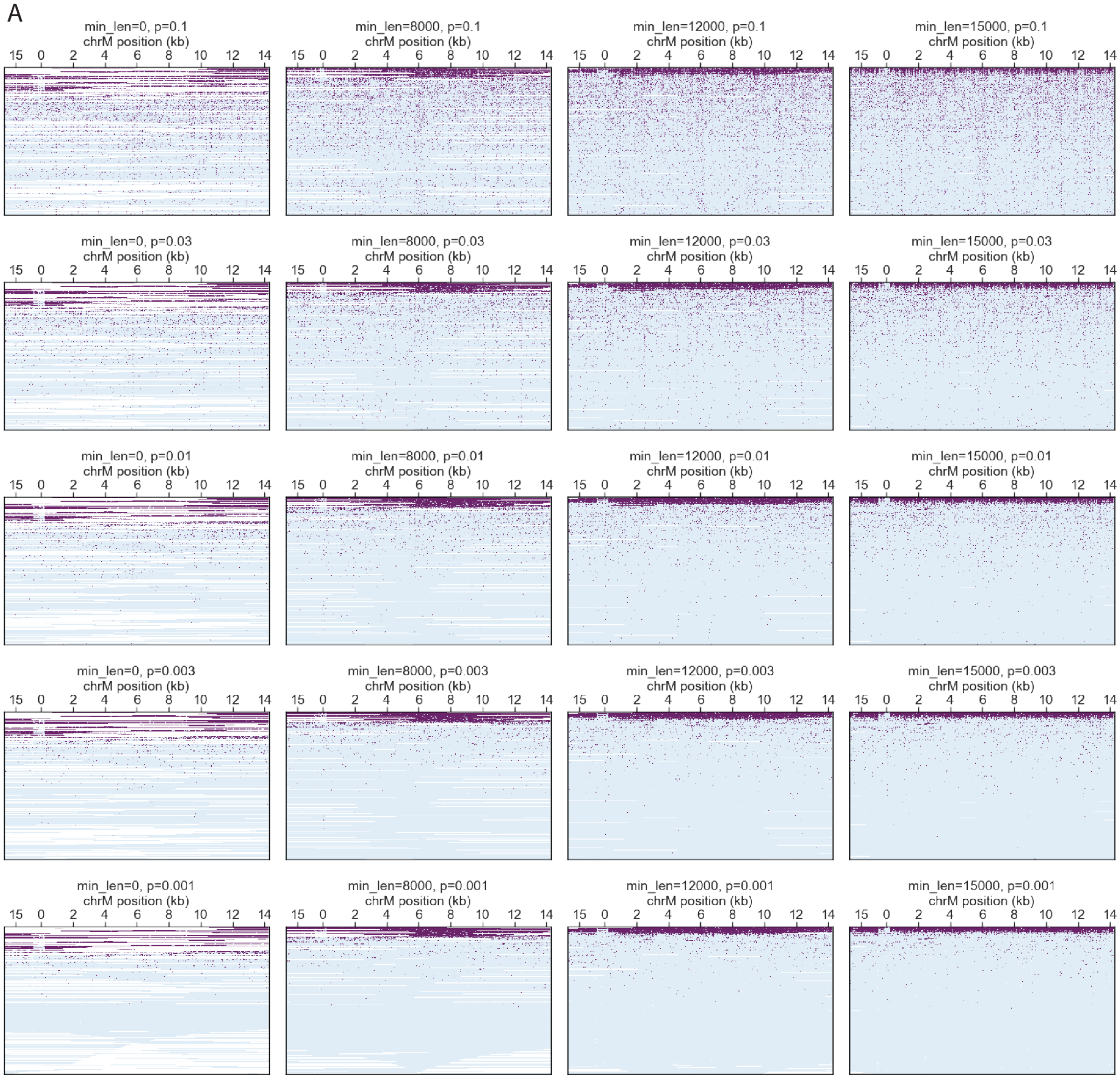


***Supplementary Figure 1 – mtSAMOSA accessibility patterns are robust across HMM transition probabilities and read-length constraints.***

***A)*** *Single-molecule accessibility heatmap after conversion of adenine methylation calls to base-level accessibility probabilities using an HMM. Rows represent individual mtDNA molecules with a length of at least min_len=0, 8, 12, and 15 kb. Molecules are sorted from top to bottom by percentage accessible and length. Figure rows are from top of bottom in order of HMM transition probabilities: p=0.1, 0.03, 0.01, 0.003, and 0.001. Purple indicates accessible DNA, whereas light blue indicates inaccessible DNA.*

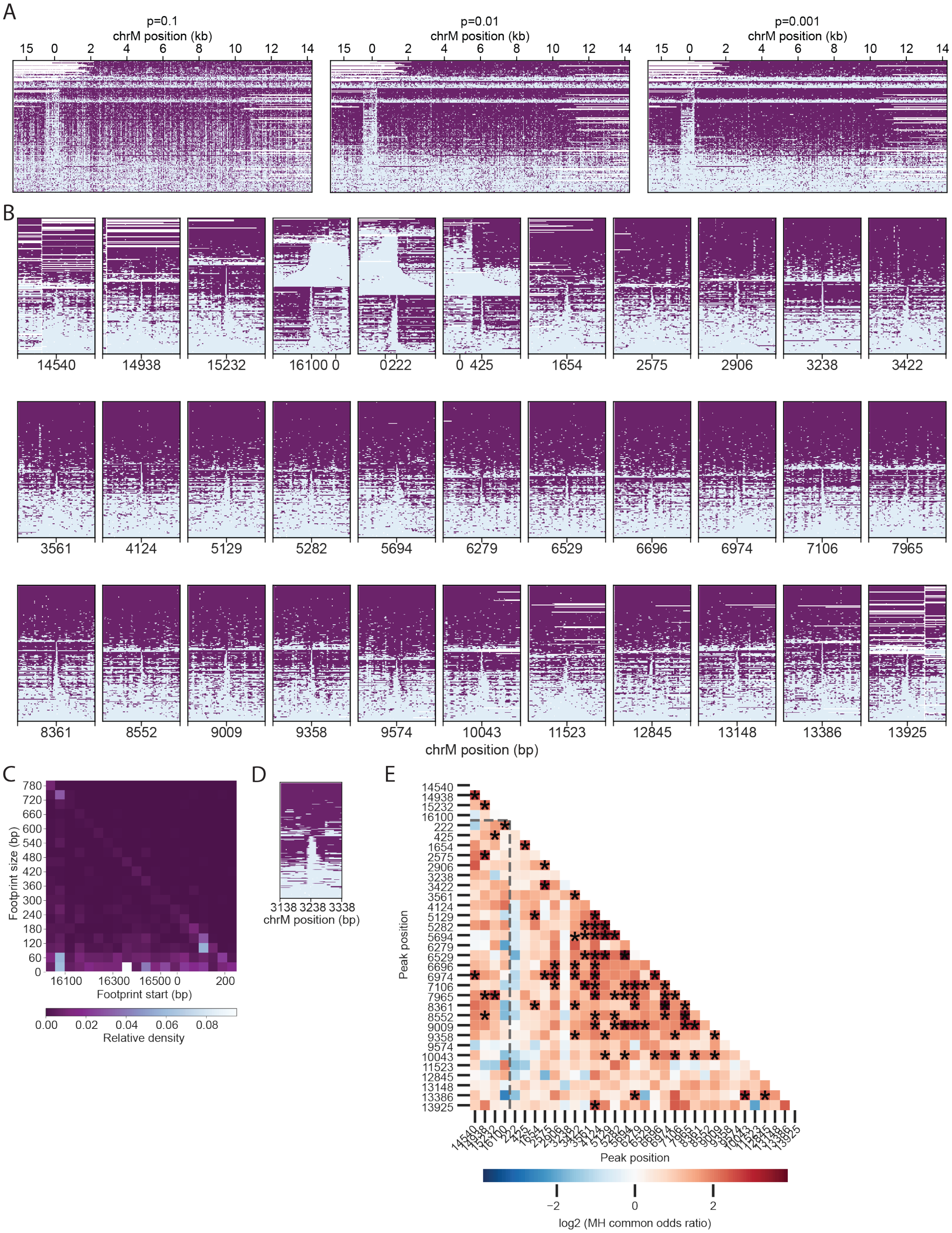


***Supplementary Figure 2 – Local footprint analysis of broadly accessible mtDNA molecules reveals distinct protected configurations.***
***A)*** *Accessibility heatmap of high-methylation mtDNA molecules with HMM transition probabilities, p-0.1, 0.01, and 0.001. Molecules have a minimum length of 12kb and are sorted by accessibility at anchor positions, 199 and 11,730 bp.* ***B)*** *Local accessibility windows of ±750 bp with a total window size of 1,500 bp centered around the local maxima peaks called in Fig. 1H and sorted by accessibility and footprint size at the peak position.* ***C)*** *Distribution of footprint start position and size in*

*high-methylation mtDNA molecules across the 16,019-250 bp window. The heatmap shows relative density binned by footprint start position and footprint size and reveals prominent bins containing footprints <80 bp starting near 16,080 bp, footprints <40 bp starting near 16, 360 bp, and a longer 720-800 bp footprint starting near 16,080 bp. Footprints longer than 800 bp (2.1% of all footprints are not shown).* ***D)*** *Local accessibility window of the annotated MTERF-binding site at position 3,238 bp ± 100 bp window.* ***E)*** *Pairwise association analysis of local maxima peaks called in Fig. 1H within high-methylation mtDNA molecules. Peak co-occurrence was quantified using the log2 Mantel–Haenszel common odds ratio, and red, positive values indicate footprints co-occurring on the same mtDNA molecule, whereas blue, negative values indicate anti-correlated footprints. Dashed lines indicate the circular mtDNA genome junction. n=204 open-group molecules. P-values by Cochran–Mantel–Haenszel test listed in Table S1.*

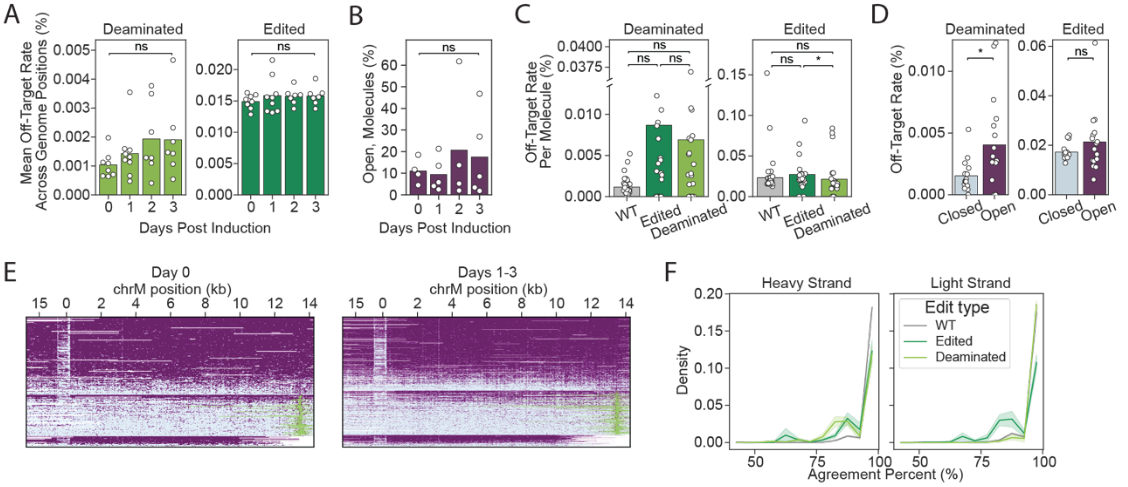


***Supplementary Figure 3 – DdCBE activity is a molecule-level property but not predicted by mtDNA accessibility.***
***A)*** *Quantification of off-target deamination (left) and edit (right) rates across 3 days after DdCBE induction. Dots represent individual biological replicates, and bars represent group means. Off-target deaminations showed a small increase after induction but did not reach significance (n=8, 9, 7, and 7 biological replicates for days 0, 1, 2, and 3 respectively; P=0.289 by one-way ANOVA). Off-target edits did not significantly change (n=8, 9, 7, and 7 biological replicates for days 0, 1, 2, and 3 respectively; P=0.735 by one-way ANOVA).* ***B)*** *Percent mtDNA molecules classified as open by mtSAMOSA across 3 days after DdCBE induction. Dots represent biological replicates; bars represent mean values. The percentage of molecules classified as open did not differ across induction days (n=4, 5, 4, and 5 biological replicates for days 0, 1, 2, and 3 respectively; P=0.742 by one-way ANOVA).* ***C)*** *Per-molecule off-target rates stratified by target-site editing state. Per-molecule off-target deamination (left) and edit (right) rates were compared between molecules classified as wild-type, edited, or deaminated at the DdCBE target site. Dots represent biological replicate means; bars represent group means. For off-target deamination rates, no comparison remained significant after correction, although molecules carrying an on-target deamination showed increased off-target deamination rates relative to wild-type molecules (n=22 paired biological replicates, P=0.0987 by Wilcoxon signed-rank test with Holm correction). Wild-type and vs. edited molecules (n=22 paired biological replicates, P=0.212 by Wilcoxon signed-rank test with Holm correction) and edited vs. deaminated molecules (n=21 paired biological replicates, P=0.906 by Wilcoxon signed-rank test with Holm correction) were not significantly different. For off-target double-stranded edit rates, molecules carrying an on-target edit showed higher off-target edit rates than molecules carrying an on-target deamination (n=21 paired biological replicates, P=0.0113 by Wilcoxon signed-rank test with Holm correction). Wild-type vs. edited molecules (n=22 paired biological replicates, P = 0.117 by Wilcoxon signed-rank test with Holm correction) and wild-type vs. deaminated molecules (n=22 paired biological replicates, P=0.117 by Wilcoxon signed-rank test with Holm correction) were not significantly different.* ***D)*** *Off-target deamination (left) and edit (right) rates stratified by accessibility state. Molecules were classified as open or closed by mtSAMOSA. Dots represent biological replicate means; bars represent group means. Open molecules showed higher off-target deamination rates than closed molecules (n=16 paired biological replicates, P=0.0379 by paired t-test with Holm correction). Off-target edit rates were not significantly different between open and closed molecules (n=16 paired biological replicates, P=0.230 by paired t-test with Holm correction).* ***E)*** *Accessibility heatmap of high-methylation mtDNA molecules, sorted by accessibility at target site 13,493 bp and separated by day 0 and days 1-3. Purple indicates accessible DNA, light blue indicates inaccessible DNA, and green indicates inaccessible DNA footprints spanning target site 13,493 bp.* ***F)*** *Distribution of per-molecule subread agreement percentages at the target site for wild-type, edited, and deaminated molecules, stratified by strand. Agreement percentage was calculated as the percent of subreads matching the CCS base call at the target position. Wild-type molecules clustered around high agreement on both strands. On the heavy strand, edited and deaminated molecules showed broader distributions with an increased lower-agreement cluster, whereas on the light strand, deaminated molecules retained high agreement and edited molecules showed a lower-agreement cluster. This pattern is consistent with strand-specific subread heterogeneity at deaminated or edited sites.*

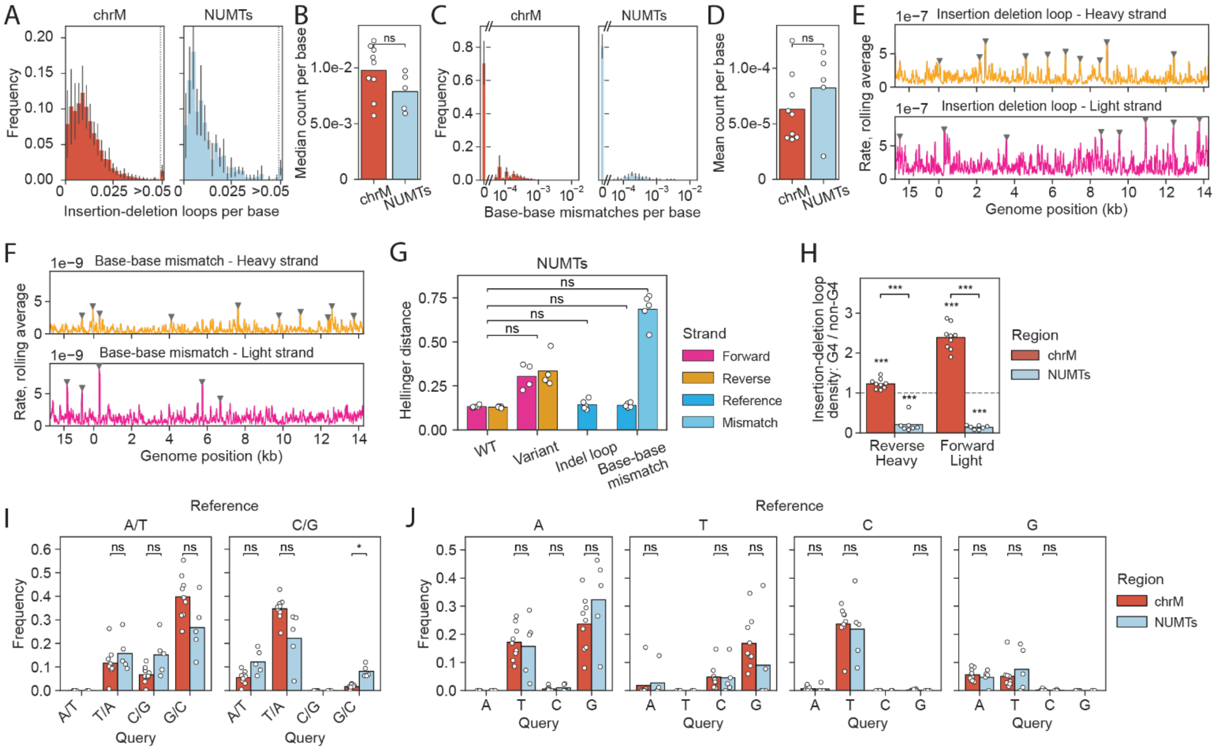


***Supplementary Figure 4 – Native mtDNA mismatches are strand-specific and associated with G4 motifs.***
***A)*** *Per-molecule distributions of IDLs per base in mtDNA and nuclear NUMT DNA.* ***B)*** *Median IDL count per base per molecule for DNA sources shown in (E). MtDNA and NUMT DNA did not differ significantly (n=5 paired replicates, P=0.0625 by Wilcoxon signed-rank test).* ***C)*** *Per-molecule distributions of base-base mismatches per base in mtDNA and nuclear NUMT DNA.* ***D)*** *Mean base-base mismatch count per base per molecule for DNA sources shown in (G). MtDNA and NUMT DNA did not differ significantly in base-base mismatch burden (n=5 paired replicates, P=0.812 by Wilcoxon signed-rank test).* ***E-F)*** *Rolling-average mismatch rates of (E) IDLs and (F) base-base mismatches, stratified by heavy and light strands. Rates were calculated in 50 bp rolling windows across n=8 biological replicates. Gray triangles mark local maxima calculated with a prominence threshold scaled to each signal. Neither IDLs or base-base mismatches showed a clear regional hotspot, suggesting that light strand enrichment of mismatches is distributed across the entire mitochondrial genome rather than any regional hotspots.* ***G)*** *Hellinger distances in nuclear NUMT DNA for subread composition, stratified by strand and variant or mismatch type. Dots represent sample-level means. Double-stranded variants had a higher mean Hellinger distance relative to wild type positions on both strands, but the difference did not reach statistical significance after correction (n=4 biological replicates, P=0.375 by Wilcoxon signed-rank test with Holm correction). No significant difference between strands was detected at wild-type (n=5 biological replicates, P=1.00 by Wilcoxon signed-rank test with Holm correction) or double-stranded variant positions (n=4 biological replicates, P=1.00 by Wilcoxon signed-rank test with Holm correction). At IDLs, Hellinger distances for nucleotides opposite gaps did not differ significantly from wild-type positions (n=5 biological replicates, P=0.625 by Wilcoxon signed-rank test with Holm correction). At base-base mismatches, the mismatch-containing strand had a higher mean Hellinger distance compared to wild type but this difference was not significant after correction (n=5 biological replicates, P=0.250 by Wilcoxon signed-rank test with Holm correction). Hellinger distances on the reference-matching strand did not differ significantly from wild-type positions (n=5 biological replicates, P=0.625 by Wilcoxon signed-rank test with Holm correction). The difference between mismatch-containing and reference-matching strands was also not statistically significant after correction (n=5 biological replicates, P=0.188 by Wilcoxon signed-rank test with Holm correction).* ***H)*** *Enrichment of IDLs within/outside of predicted G4 motifs on mtDNA and nuclear NUMT DNA. Forward and reverse refer to the IDL-bearing strand; both strands were using the same G4 mask for each region. In mtDNA, IDLs were enriched within G4 motifs on both heavy and light strands (n=9 biological replicates, P=3.18e-4 for heavy and P=5.06e-8 for light by one-sample t-test). In NUMTs, IDLs were depleted within G4 motifs on reverse and forward strands (n=7 biological replicates, P=4.08e-4 for reverse and P=9.83e-6 for forward by one-sample t-test). MtDNA showed higher G4-associated IDL enrichment than NUMTs for both strands (P=1.75e-4 by Mann–Whitney U test).* ***I)*** *Statistical comparison of complementary base substitution spectra for double-stranded substitution variants from Fig. 4F. C/G>G/C substitutions were depleted in mtDNA relative to NUMTs (n=5 biological replicates, P=0.0138 by paired t-test with Holm correction). No other substitution*

*class remained significant after correction. P-values listed in Table S1. **J)** Statistical comparison of base substitution spectra for single-stranded base-base mismatches from Fig. 4G. A>G were depleted in mtDNA relative to NUMTs but did not reach statistical significance after correction ($n=5$ biological replicates, $P=0.465$ by paired t-test with Holm correction). No other substitution remained significant after correction. P-values listed in Table S1.*
